# *Trichomonas vaginalis* hijacks host TGF-β/SOX9 signaling to remodel viral entry receptor expression and enhance HPV susceptibility

**DOI:** 10.64898/2026.12.27.776962

**Authors:** Yani Zhang, Tianmeng Song, Yichen Zhao, Xue Cao, Zihao Fu, Shuying He, Fanqiang Wu, Jiahao Wang, Xiaowei Tian, Zhenke Yang, Shuai Wang, Zhenchao Zhang, Xuefang Mei

**Affiliations:** Xinxiang Key Laboratory of Pathogenic Biology, Department of Pathogenic Biology, School of Basic Medical Sciences, Henan Medical University, Xinxiang 453003, Henan, China

**Keywords:** *Trichomonas vaginalis*, human papillomavirus, SOX9, transforming growth factor-β, HSPG2, CD151

## Abstract

*Trichomonas vaginalis* (*T. vaginalis*) is one of the most prevalent non-viral sexually transmitted pathogens worldwide and an important risk factor for human papillomavirus (HPV) infection. Previous studies have shown that *T. vaginalis* promotes HPV infection by upregulating the host entry receptors HSPG2 and CD151; however, the upstream regulatory mechanisms remain poorly understood. Here, we combined transcriptomic profiling, bioinformatic analyses, and *in vitro* and *in vivo* infection models to investigate the molecular basis of *T. vaginalis*-mediated enhancement of HPV pseudovirus entry. Integrated transcriptomic and transcription factor analyses identified four candidate regulators, among which SOX9 was the only factor consistently upregulated in both infected HaCaT cells and mouse vaginal tissues. Chromatin immunoprecipitation and dual-luciferase reporter assays showed that SOX9 binds to the promoters of HSPG2 and CD151 and promotes their transcription. Further experiments showed that *T. vaginalis* infection activates host TGF-β signaling, leading to increased SOX9 expression and nuclear accumulation. TGF-β-dependent p38 MAPK activation also contributes to SOX9 protein stability. Inhibition of TGF-β receptor signaling reduced SOX9, HSPG2, and CD151 expression and attenuated the increase in HPV pseudovirus entry induced by *T. vaginalis*. We also examined the parasite factor involved in this response. TvAP33 knockdown reduced the expression of SOX9, HSPG2, and CD151 and attenuated the enhancement of HPV18 pseudovirus entry, whereas its overexpression produced the opposite effects. These effects were partly reversed by SD208 treatment, supporting the involvement of TGF-β receptor signaling in this process. By contrast, TvAP65 did not alter SOX9 expression, suggesting that its effects on HSPG2 and CD151 may involve a SOX9-independent mechanism. These findings provide insight into how *T. vaginalis* regulates host HPV entry-associated factors and enhances HPV pseudovirus entry through the TGF-β/SOX9 pathway, highlighting the role of TvAP33 in this process.

## Introduction

*Trichomonas vaginalis* (*T. vaginalis*) is a common sexually transmitted protozoan that causes trichomoniasis, with an estimated 156.3 million new infections globally in 2020 (Organization, 2024). Epidemiological studies and meta-analyses have demonstrated that *T. vaginalis* infection is associated with persistent human papillomavirus (HPV) infection, cervical intraepithelial neoplasia, and cervical cancer, while also increasing the risk of human immunodeficiency virus (HIV) infection (Fazlollahpour-Naghibi et al., 2023; Hamar et al., 2023; Mei et al., 2023; Organization, 2024; Rowley et al., 2019). Persistent infection with high-risk HPV (hrHPV) is the major cause of cervical cancers (Malagón, Franco, Tejada, & Vaccarella, 2024; Schiffman et al., 2016). Understanding how *T. vaginalis* promotes HPV infection is important for preventing persistence HPV infection and cervical cancer.

The vaginal environment can influence HPV acquisition and persistence through changes in epithelial barrier function, local inflammation, and host immunity (Dong et al., 2023; Nicolò et al., 2021; Ntuli, Mtshali, Mzobe, Liebenberg, & Ngcapu, 2022). *T. vaginalis* infection has been proposed to affect HPV susceptibility through epithelial damage, inflammatory responses, alterations in the vaginal microbial environment, and changes in mucosal immunity (Fichorova, 2009; Mercer & Johnson, 2018; Osafo, Lin, Dong, & Sun, 2023). These mechanisms may help to understand the association between the two infections, but they do not explain how *T. vaginalis* directly enhances the host’s susceptibility to HPV infection at the molecular level.

HPV entry involves a series of interactions between viral particles and the host cell molecules. Heparan sulfate proteoglycans facilitate the initial attachment of HPV particles, while tetraspanin proteins and integrins are related to the subsequent internalization of viral particles and their transport within the cells (Ozbun & Campos, 2021; Raff et al., 2013; Scheffer, Berditchevski, & Florin, 2014). HSPG2 (perlecan), an extracellular matrix proteoglycan expressed in epithelial tissues, has also been implicated in HPV entry and the processes of cell adhesion and signal transduction (Sapp & Bienkowska-Haba, 2009; Zou et al., 2016). CD151 is a tetraspanin that participates in membrane construction and is also related to the internalization process of HPV (Raff et al., 2013). In our previous studies, we found that the *T. vaginalis* adhesins TvAP33 and TvAP65 increased HSPG2 and CD151 expression and enhanced HPV pseudovirus entry in HaCaT and mouse vaginal tissues. Knockdown of either adhesin or of HSPG2/CD151 reduced the ability of *T. vaginalis* to enhance HPV pseudovirus entry (Mei et al., 2025; Sheng et al., 2025). These findings suggested that changes in host entry-associated factors contribute to the effect of *T. vaginalis* on HPV susceptibility. However, the upstream signaling pathways and transcriptional mechanisms that regulate HSPG2 and CD151 during *T. vaginalis* infection remain unclear.

These observations led us to consider how *T. vaginalis* alters the expression of HSPG2 and CD151. We hypothesized that infection might induce host transcriptional programs to regulate these entry-associated factors. To address this question, we combined transcriptome analysis with transcription factor prediction and experimental validation in HaCaT cells and mouse vaginal tissues. Subsequently, we examined the relationship between the identified transcriptional regulatory factors, upstream host signaling pathway, and HPV pseudovirus entry, and explored whether TvAP33 and TvAP65 were involved. This study allowed us to define the host regulatory pathway associated with *T. vaginalis*-induced changes in HPV entry-associated molecules.

## Results

### Identification of SOX9 as a candidate transcription factor induced by *T. vaginalis* infection

RNA-seq analysis of HaCaT cells identified 433 upregulated and 235 downregulated genes following *T. vaginalis* infection compared with uninfected cells (**Fig. 1A**). To search for transcription factors that might regulate HSPG2 and CD151, we compared transcription factor prediction results of these two genes (**Fig. 1B-C**) with the differentially expressed genes identified by RNA-seq. Four candidate transcription factors, namely SOX9, PHB, SRSF9, and TP63, were identified from this analysis (**Fig. 1D**). We then examined the expression of these candidates in *T. vaginalis*-infected HaCaT cells. SOX9 mRNA increased significantly after infection, whereas the expression of PHB, SRSF9, and TP63 did not differ significantly from that in uninfected cells (**Fig. 1E**). Western blotting also showed an increase in SOX9 protein abundance following infection (**Fig. 1F**). We next examined SOX9 expression in vaginal tissues from *T. vaginalis*-infected mice. The results showed that both SOX9 mRNA and protein levels were higher in infected tissues than in controls (**Fig. 1G-H**). Immunohistochemical staining further showed increased SOX9 expression in the vaginal epithelium after infection (**Fig. 1I-K**). These results identified SOX9 as a candidate transcription factor for further investigation of HSPG2 and CD151 regulation during *T. vaginalis* infection.

**Figure 1.**
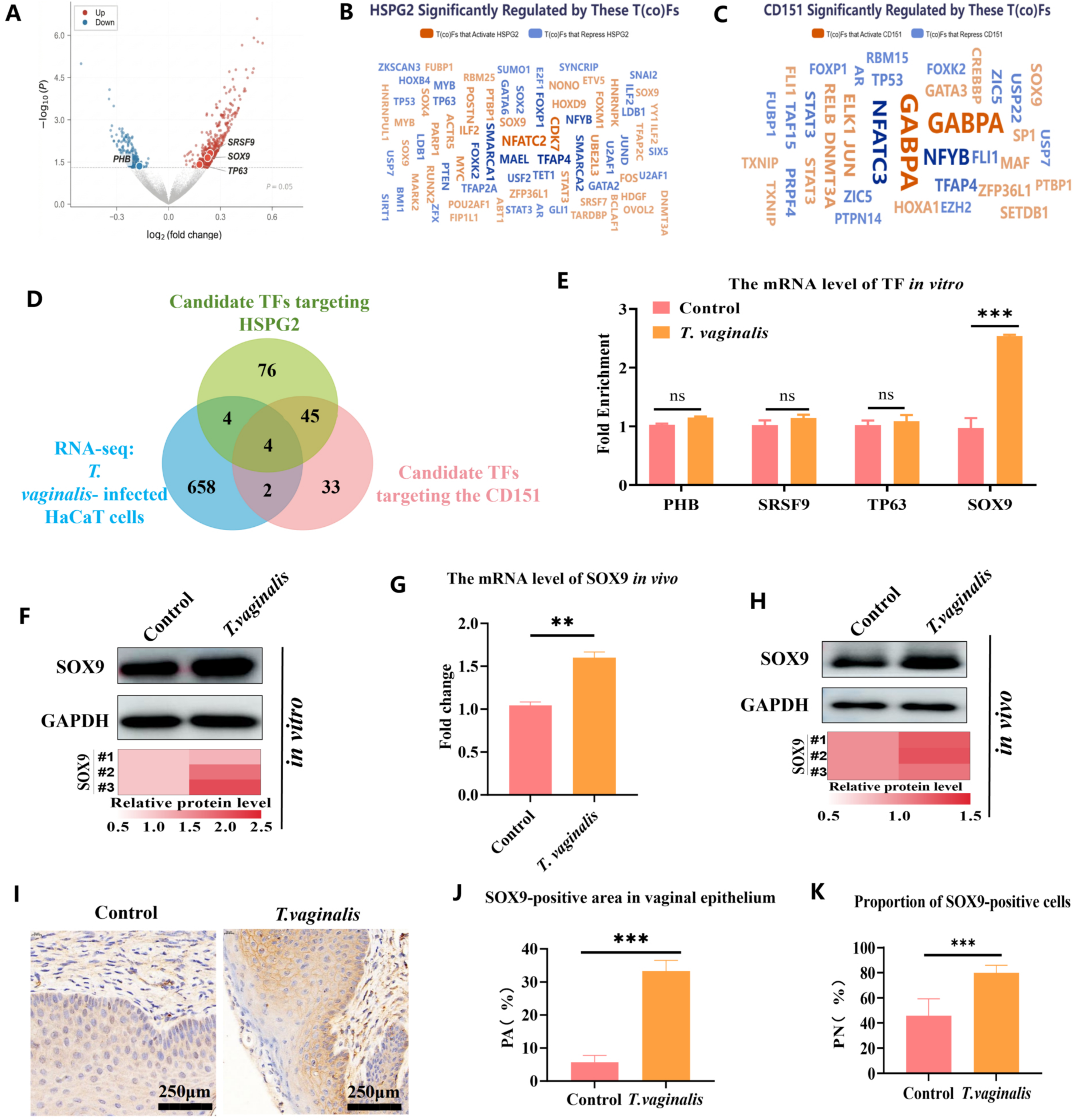
Identification of SOX9 as a host transcription factor upregulated by *T. vaginalis* infection. (A) Volcano plot of differentially expressed genes in HaCaT cells following *T. vaginalis* infection compared with uninfected controls. (B-C) Prediction of transcription factors potentially binding to the HSPG2 and CD151 promoters. (D) Venn diagram showing the overlap between differentially expressed genes identified by RNA-seq and predicted transcription factors targeting the HSPG2 and CD151 promoters. Four candidates were identified: SOX9, PHB, SPSF9, and TP63. (E) qPCR analysis of candidate transcription factor mRNA expression in *T. vaginalis*-infected HaCaT cells. (F) Western blot analysis of SOX9 protein expression in HaCaT cells following *T. vaginalis* infection. (G-H) qPCR and western blot analyses of SOX9 mRNA and protein expression in vaginal tissues from *T. vaginalis*-infected mice. (I-K) Representative immunohistochemical images of SOX9 expression in mouse vaginal epithelium after *T. vaginalis* infection is shown in (I). Quantification of the SOX9-positive area and the SOX9-positive cells is shown in (J) and (K), respectively. ns, not significant; \*\**P* < 0.01, \*\*\**P* < 0.001.

### SOX9 activates HSPG2 and CD151 transcription

We next examined whether SOX9 directly regulates HSPG2 and CD151 expression. By analyzing the promoter sequences of these genes using JASPAR, we found that candidate SOX9-binding motifs were present in both genes (**Fig. 2A**). ChIP-qPCR showed enrichment of SOX9 at the HSPG2 and CD151 promoter regions (**Fig. 2B-C**). We next assessed the transcriptional activity of these promoters using dual-luciferase reporter assays. SOX9 overexpression markedly increased the activity of wild-type HSPG2 and CD151 promoter constructs, whereas mutation of the predicted SOX9-binding motifs largely abolished this effect (**Fig. 2D-G**). Furthermore, SOX9 knockdown significantly decreased HSPG2 and CD151 mRNA and protein expression (**Fig. 2H-J**), whereas SOX9 overexpression enhanced their expression in HaCaT cells (**Fig. 2K-M**). These data support direct transcriptional regulation of HSPG2 and CD151 by SOX9.

**Figure 2.**
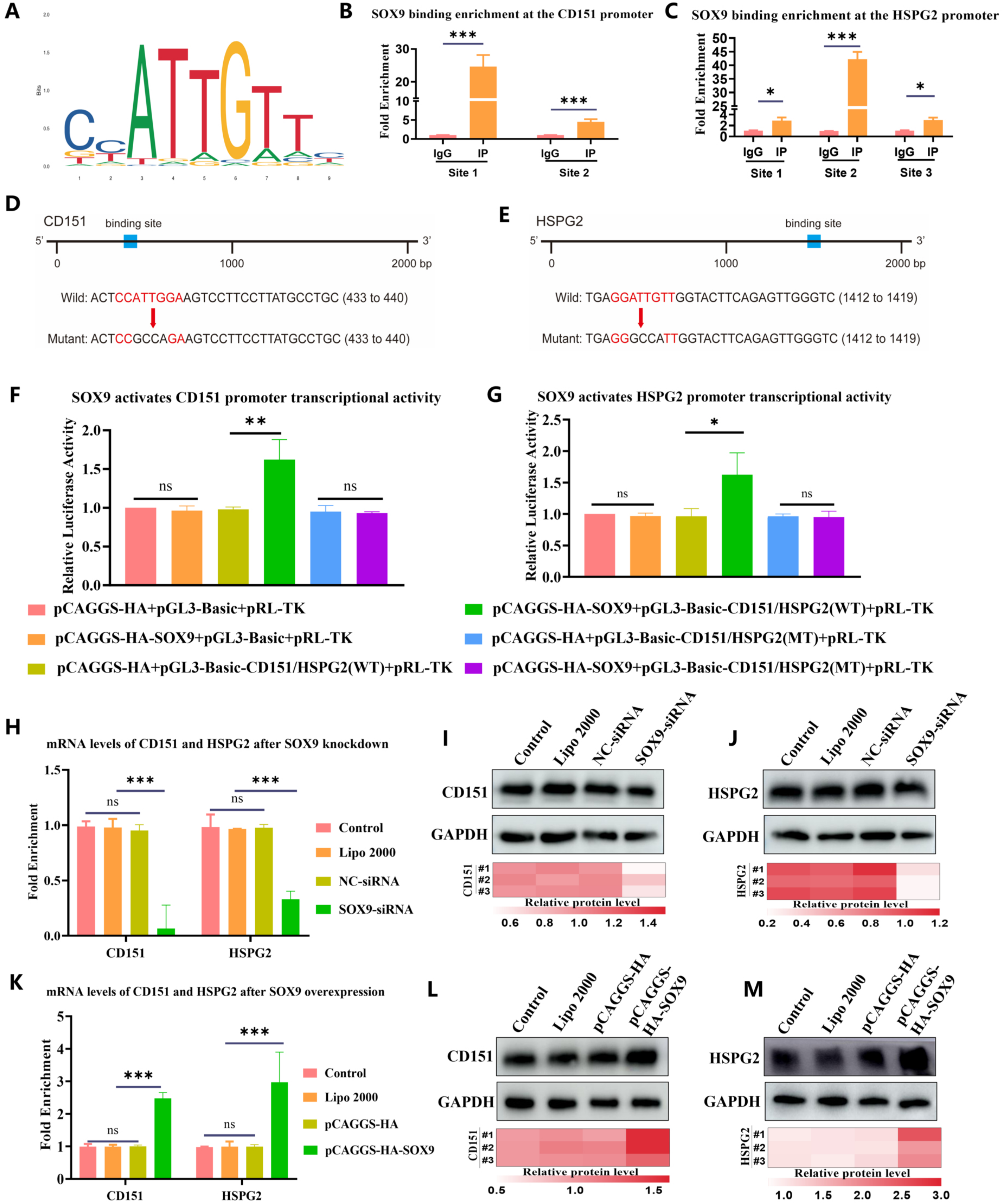
SOX9 regulates HSPG2 and CD151 transcription. (A) Predicted SOX9-binding motif identified using the JASPAR database. (B-C) ChIP-qPCR analysis of SOX9 enrichment at the CD151 and HSPG2 promoter regions. Normal IgG was used as a negative control. (D-E) Schematic representation of wild-type (WT) and mutant (MT) SOX9-binding sites in the CD151 and HSPG2 promoter. Red marks indicate the mutated nucleotide positions. (F-G) Dual-luciferase reporter assays dof CD151 and HSPG2 promoter activity. WT or MT promoter reporter constructs were co-transfected with control or SOX9-overexpression plasmids. (H) qPCR analysis of CD151 and HSPG2 mRNA levels in HaCaT cells following SOX9 knockdown. (I-J) Western blot analysis and heatmap quantification of CD151 and HSPG2 protein levels after SOX9 knockdown. (K) qPCR analysis of CD151 and HSPG2 mRNA levels following SOX9 overexpression. (L-M) Western blot analysis and heatmap quantification of CD151 and HSPG2 protein levels after SOX9 overexpression. ns, not significant; \**P* < 0.05, \*\**P* < 0.01, \*\*\**P* < 0.001.

### *T. vaginalis* infection increases TGF-β production

Pathway enrichment analysis of the transcriptomic data revealed the TGF-β signaling pathway among the pathways altered after *T. vaginalis* infection (**Fig. 3A**). We therefore measured TGF-β expression and secretion in infected HaCaT cells. Compared with uninfected cells, *T. vaginalis* infection increased TGF-β mRNA and intracellular protein levels and also increased TGF-β concentrations in the culture supernatant (**Fig. 3B-D**). Consistent with these *in vitro* findings, *T. vaginalis* infection markedly elevated TGF-β mRNA and protein levels in mouse vaginal tissues and increased TGF-β concentrations in vaginal lavage fluid (**Fig. 3E-G**). Immunohistochemical staining showed stronger TGF-β staining in the vaginal epithelium of infected mice than in controls (**Fig. 3H-J**). Thus, *T. vaginalis* infection was associated with increased TGF-β production in both the cell and mouse models.

**Figure 3.**
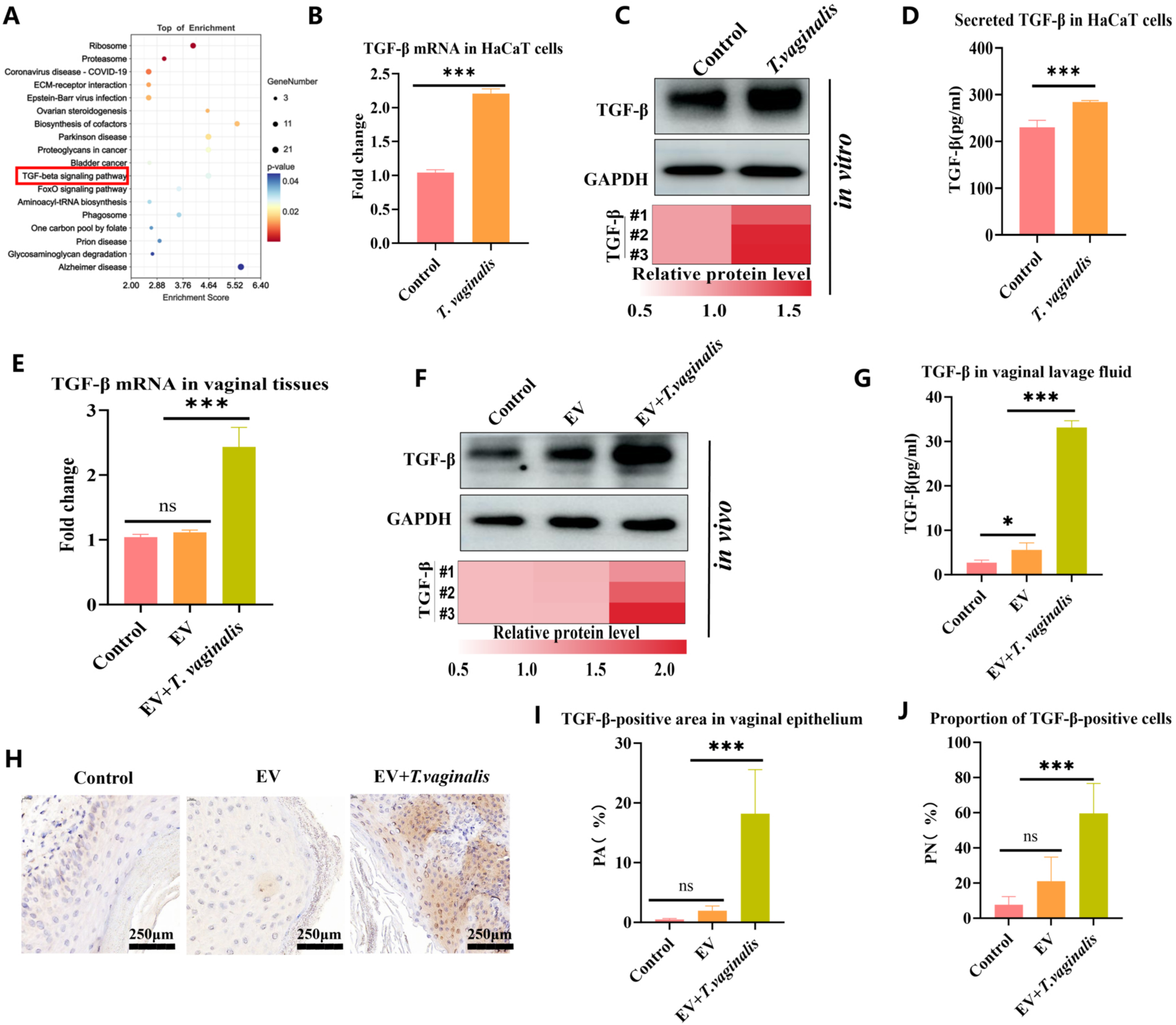
TGF-β expression in HaCaT cells and mouse vaginal tissues following *T. vaginalis* infection. (A) KEGG pathway enrichment analysis of differentially expressed genes in *T. vaginalis*-infected HaCaT cells. Dot size represents the number of genes enriched in each pathway, and color intensity represents the adjusted *P* value. (B–D) TGF-β expression in HaCaT cells after 24 h of *T. vaginalis* infection. TGF-β mRNA levels were measured by qPCR (B), and cellular TGF-β protein levels were examined by western blot with heatmap quantification (C). TGF-β concentrations in culture supernatants were measured by ELISA (D). (E–G) TGF-β expression in mouse vaginal tissues and lavage fluid. The experimental groups comprised untreated mice, mice treated with estradiol valerate (EV) alone, and EV-treated mice infected with *T. vaginalis*. TGF-β mRNA and protein levels in vaginal tissues were measured by qPCR (E) and western blot (F), respectively. TGF-β concentrations in vaginal lavage fluid were determined by ELISA (G). (H–J) Immunohistochemical staining of TGF-β in mouse vaginal tissues. Representative images are shown in (H); the TGF-β-positive staining area and the proportion of TGF-β-positive cells are quantified in (I) and (J), respectively. ns, not significant; \**P* < 0.05, \*\*\**P* < 0.001.

### TGF-β receptor signaling contributes to SOX9 induction and nuclear accumulation during *T. vaginalis* infection

Following the induction of TGF-β expression by *T. vaginalis* infection, we next investigated whether the canonical SMAD2/3 pathway was activated and involved in SOX9 regulation. Western blot analysis revealed that *T. vaginalis* infection markedly increased the phosphorylation of SMAD2 and SMAD3 (**Fig. 4A-B**) without affecting total SMAD2/3 protein levels in HaCaT cells (**Supplementary file 1: Figure S1**). Treatment with the TGF-β receptor inhibitor SD208 reduced the infection-induced phosphorylation of both SMAD2 and SMAD3 (**Fig. 4A-B**), confirming activation of the TGF-β/SMAD2/3 signaling.

**Figure 4.**
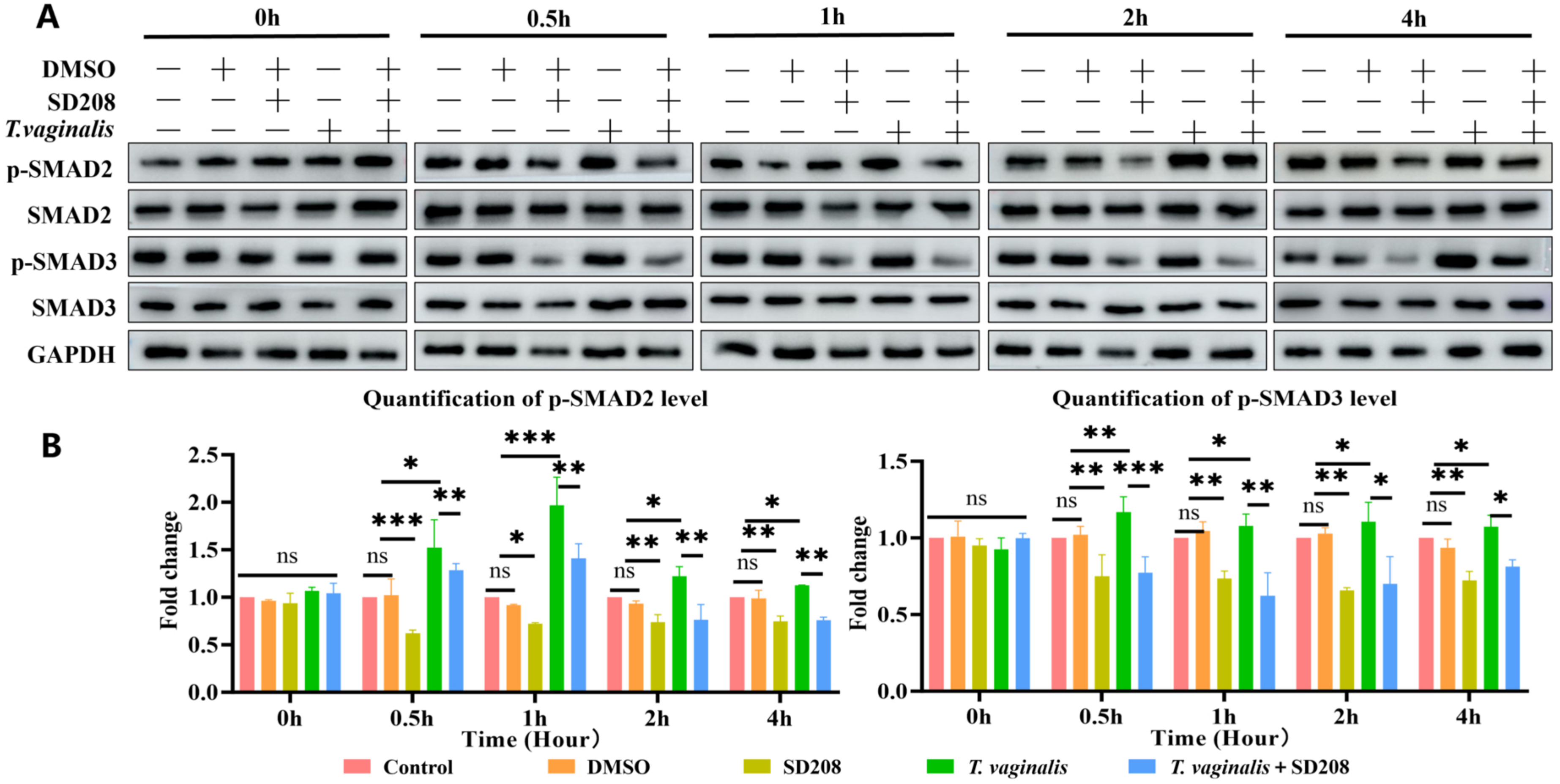
Activation of TGF-β/SMAD2/3 signaling in HaCaT cells following *T. vaginalis* infection. (A) Representative western blot images showing phosphorylation levels of SMAD2 and SMAD3 and their corresponding total protein levels in HaCaT cells collected at 0, 0.5, 1, 2, and 4 h after *T. vaginalis* infection. Cells pretreated with the TGF-β receptor inhibitor SD208 were included to evaluate the dependence of p-SMAD2/3 activation on TGF-β signaling. (B) Densitometric quantification of p-SMAD2 and p-SMAD3 levels normalized to their corresponding total SMAD2 and SMAD3 protein levels. ns, not significant; \**P* < 0.05, \*\**P* < 0.01, \*\*\**P* < 0.001.

Subsequently, we investigated whether the TGF-β signaling contributes to the upregulation of SOX9. The results showed that SD208 treatment reduced the expression level of SOX9 protein in HaCaT cells infected with *T. vaginalis* (**Fig. 5A**) and in the vaginal tissues from infected mice (**Fig. 5B**). Immunofluorescence analysis further showed that *T. vaginalis* infection increased the proportion of SOX9 in the nucleus, while SD208 treatment reduced its accumulation within the nucleus **(Fig. 5C**). These results place the TGF-β/SMAD2/3 signaling upstream of the increase in SOX9 expression and nuclear accumulation during *T. vaginalis* infection.

**Figure 5.**
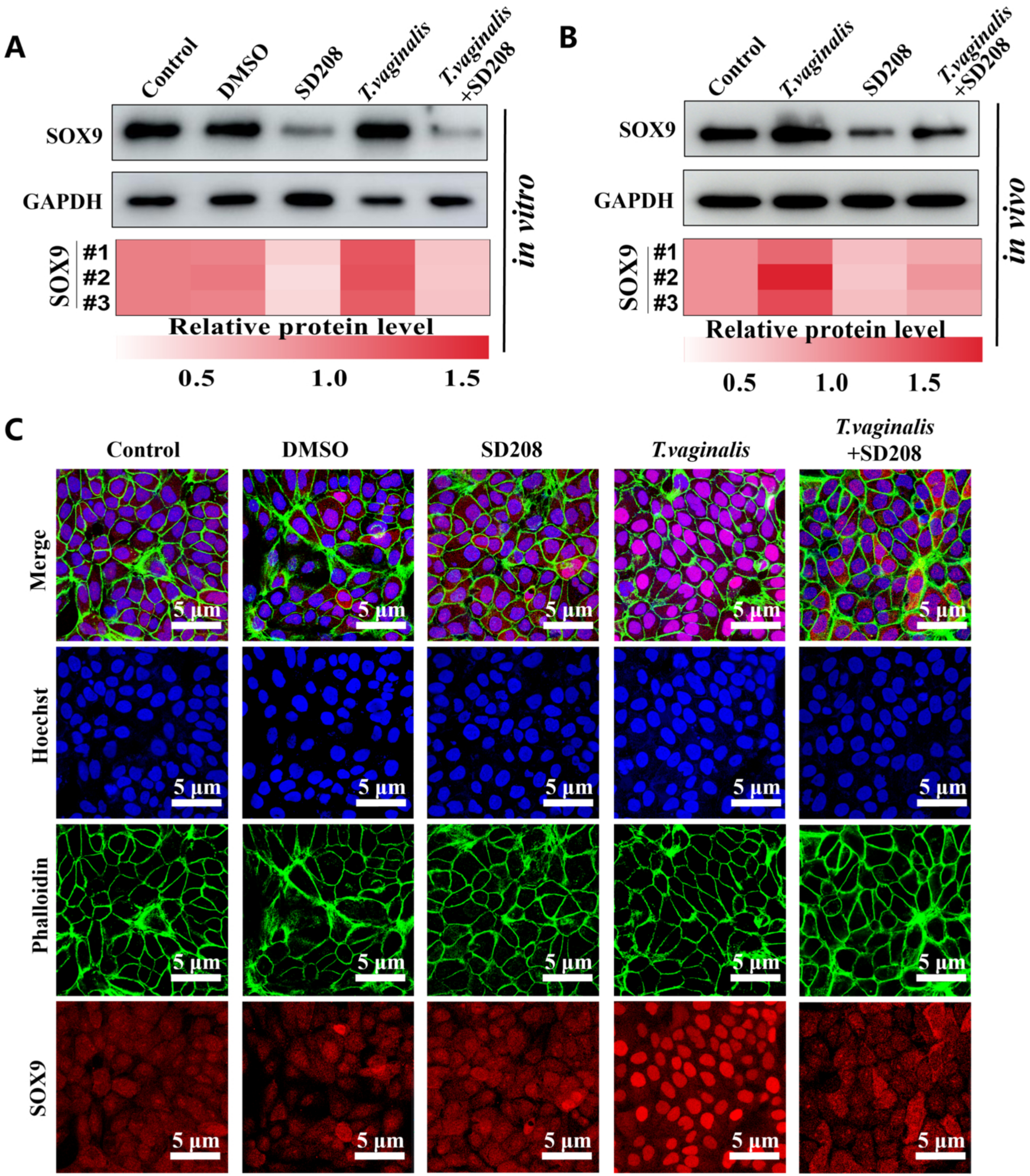
Effects of TGF-β receptor inhibition on SOX9 expression and subcellular localization. (A) Western blot analysis and heatmap quantification of SOX9 protein expression in HaCaT cells treated with the conditions. (B) Western blot analysis and heatmap quantification of SOX9 expression in mouse vaginal tissues from the corresponding experimental groups. (C) Immunofluorescence staining of SOX9 in HaCaT cells following the indicated treatments. SOX9 is shown in red, nuclei are stained with Hoechst 33342 (blue), and F-actin is labeled with phalloidin (green). Merged images are shown in the upper panels.

### *T. vaginalis* promotes SOX9 protein stability through TGF-β-dependent p38 MAPK activation

Western blot analysis revealed that *T. vaginalis* infection markedly increased p38 MAPK phosphorylation, whereas total p38 MAPK protein levels remained unchanged. SD208 reduced infection-induced p38 MAPK phosphorylation, indicating that activation of p38 MAPK occurs downstream of TGF-β signaling during *T. vaginalis* infection (**Fig. 6A-B, Supplementary file 1: Figure S1**).

**Figure 6.**
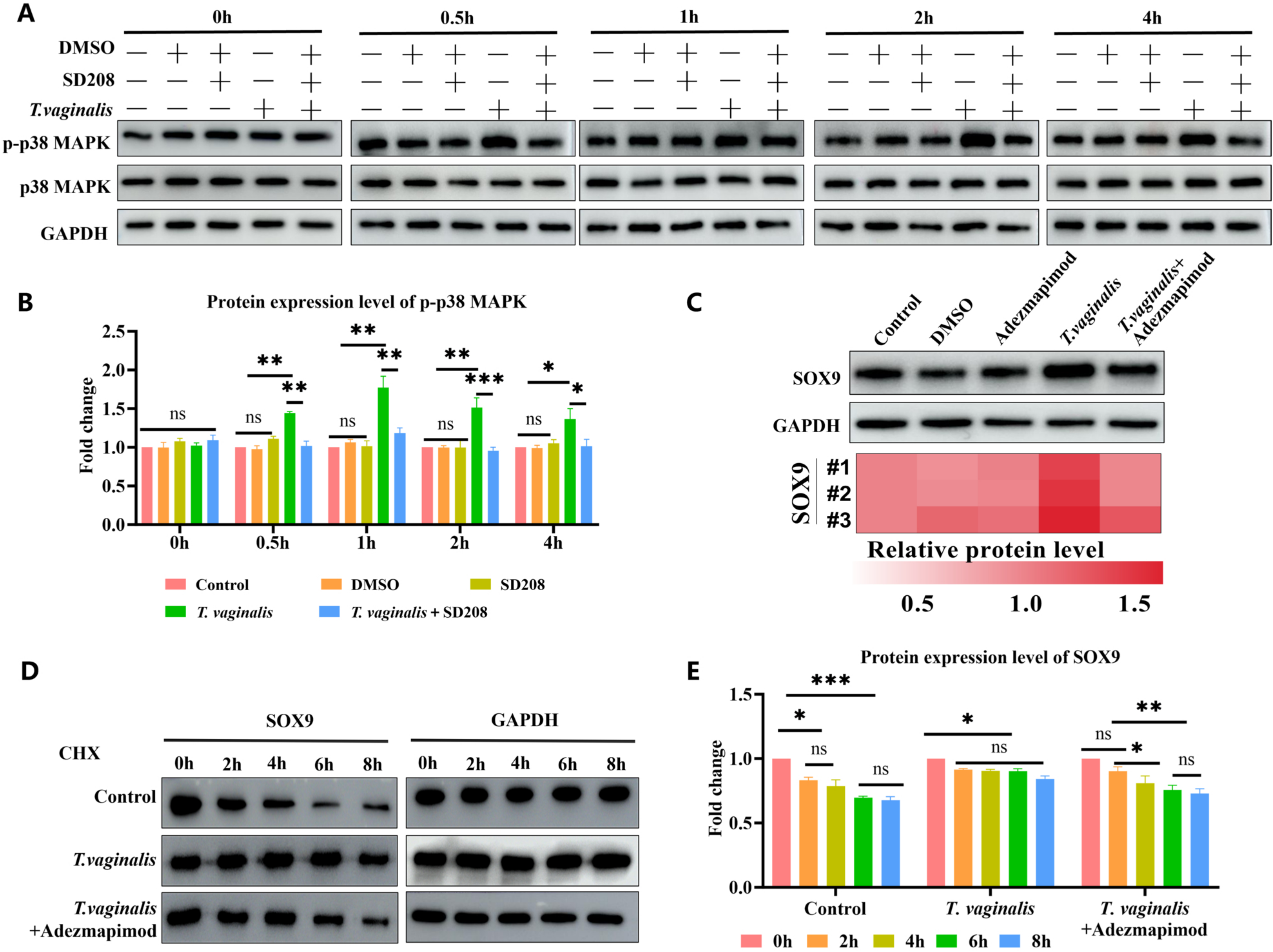
*T. vaginalis* promotes SOX9 protein stability through TGF-β-dependent activation of p38 MAPK. (A) Representative western blots of phosphorylated p38 MAPK (p-p38 MAPK) and total p38 MAPK in HaCaT cells collected at 0, 0.5, 1, 2, and 4 h after *T. vaginalis* infection. Where indicated, cells were pretreated with the TGF-β receptor inhibitor SD208. (B) Densitometric quantification of p-p38 MAPK normalized to total p38 MAPK. (C) Western blot analysis and heatmap quantification of SOX9 protein in HaCaT cells. (D) CHX chase assay of SOX9 protein. (E) Densitometric quantification of SOX9 protein during the CHX chase. ns, not significant; \**P* < 0.05, \*\**P* < 0.01, \*\*\**P* < 0.001.

To determine whether p38 MAPK contributes to SOX9 accumulation, we treated cells with Adezmapimod, a selective inhibitor of p38 MAPK activity. Inhibition of p38 MAPK activity reduced the increase in SOX9 protein induced by *T. vaginalis* infection (**Fig. 6C**). We then assessed SOX9 protein turnover using a cycloheximide chase assay. Compared with control cells, *T. vaginalis*-infected cells retained SOX9 protein for a longer period after cycloheximide treatment, whereas Adezmapimod accelerated the loss of SOX9 protein (**Fig. 6D-E**). These results indicate that p38 MAPK activity contributes to the increased stability of SOX9 protein during *T. vaginalis* infection.

### TGF-β signaling promotes HSPG2/CD151 expression and enhances HPV pseudovirus entry

The timelines for the HaCaT cell assay and the mouse vaginal infection model are shown in **Fig. 7A** and **7B**. Inhibition of TGF-β signaling with SD208 reduced the *T. vaginalis*-induced upregulation of HSPG2 and CD151 in both HaCaT cells and mouse vaginal tissues (**Fig. 7C-D**, **Fig. 7F-G**). HPV pseudovirus entry assays showed that *T. vaginalis* enhanced HPV pseudovirus entry in keratinocytes and mouse vaginal epithelium, whereas SD208 treatment attenuated this increase (**Fig. 7E, 7H and 7I**). These results indicate that TGF-β signaling contributes to *T. vaginalis*-induced HSPG2/CD151 expression and HPV pseudovirus entry. Together with the effects of TGF-β inhibition on SOX9 expression and nuclear accumulation, these finding suggest that the TGF-β–SOX9–HSPG2/CD151 pathway contributes to the altered HPV pseudovirus entry during *T. vaginalis* infection.

**Figure 7.**
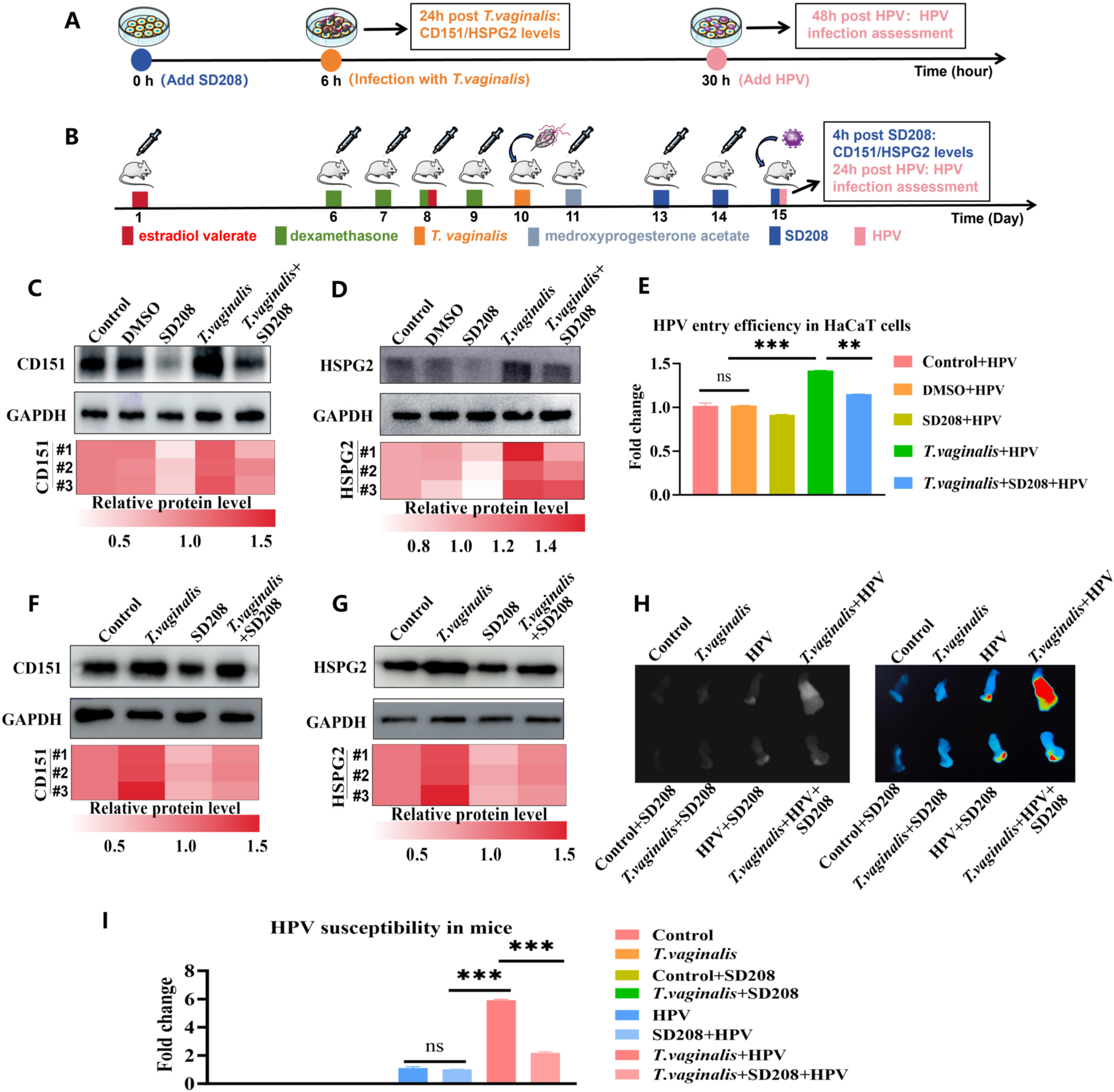
Effects of TGF-β signaling inhibition on HSPG2/CD151 expression and HPV pseudovirus entry during *T. vaginalis* infection. (A) Schematic timeline illustrating the *in vitro* experimental workflow using HaCaT cells. HaCaT cells were treated with SD208, exposed to *T. vaginalis*, and subsequently challenged with HPV pseudovirus according to the indicated schedule. (B) Schematic timeline of the *in vivo* mouse vaginal infection model. Mice were hormonally synchronized, inoculated intravaginally with *T. vaginalis*, treated with SD208, and subsequently exposed to HPV pseudovirus as indicated. (C) Western blot analysis and heatmap quantification of CD151 protein expression in HaCaT cells under the indicated treatments conditions. (D) Western blot analysis and heatmap quantification of HSPG2 protein expression in HaCaT cells under the indicated treatment conditions. (E) Relative HPV pseudovirus entry in HaCaT cells following different treatments. Luciferase activity was normalized to that of the HPV pseudovirus-only group. (F) Western blot analysis and heatmap quantification of CD151 expression in mouse vaginal tissues from the corresponding experimental groups. (G) Western blot analysis and heatmap quantification of HSPG2 expression in mouse vaginal tissues from the corresponding experimental groups. (H) Representative fluorescence microscopy images of mouse vaginal tissues following exposure to HPV pseudovirus under the indicated treatment conditions. (I) Quantification of fluorescence signals in mouse vaginal tissues. Values are expressed as fold changes relative to the HPV pseudovirus-only group. ns, not significant; \*\**P* < 0.01, \*\*\**P* < 0.001.

### TvAP33 promotes HPV pseudovirus entry through the TGF-β/SOX9 pathway

We next investigated whether TvAP33 and TvAP65 contribute to activation of the TGF-β/SOX9 pathway. Knockdown of TvAP33 reduced the *T. vaginalis*-induced upregulation of SOX9, HSPG2 and CD151 (**Fig. 8A, 8C**). Overexpression of TvAP33 in HaCaT cells, in turn, increased the expression of SOX9, HSPG2, and CD151, and SD208 largely reversed this increase (**Fig. 8B, 8D**). In contrast, neither knockdown nor overexpression of TvAP65 altered SOX9 expression (**Supplementary file 2: Figure S2**). These findings suggest that TvAP33, but not TvAP65, contributes to the regulation of SOX9 through TGF-β signaling during *T. vaginalis* infection.

**Figure 8.**
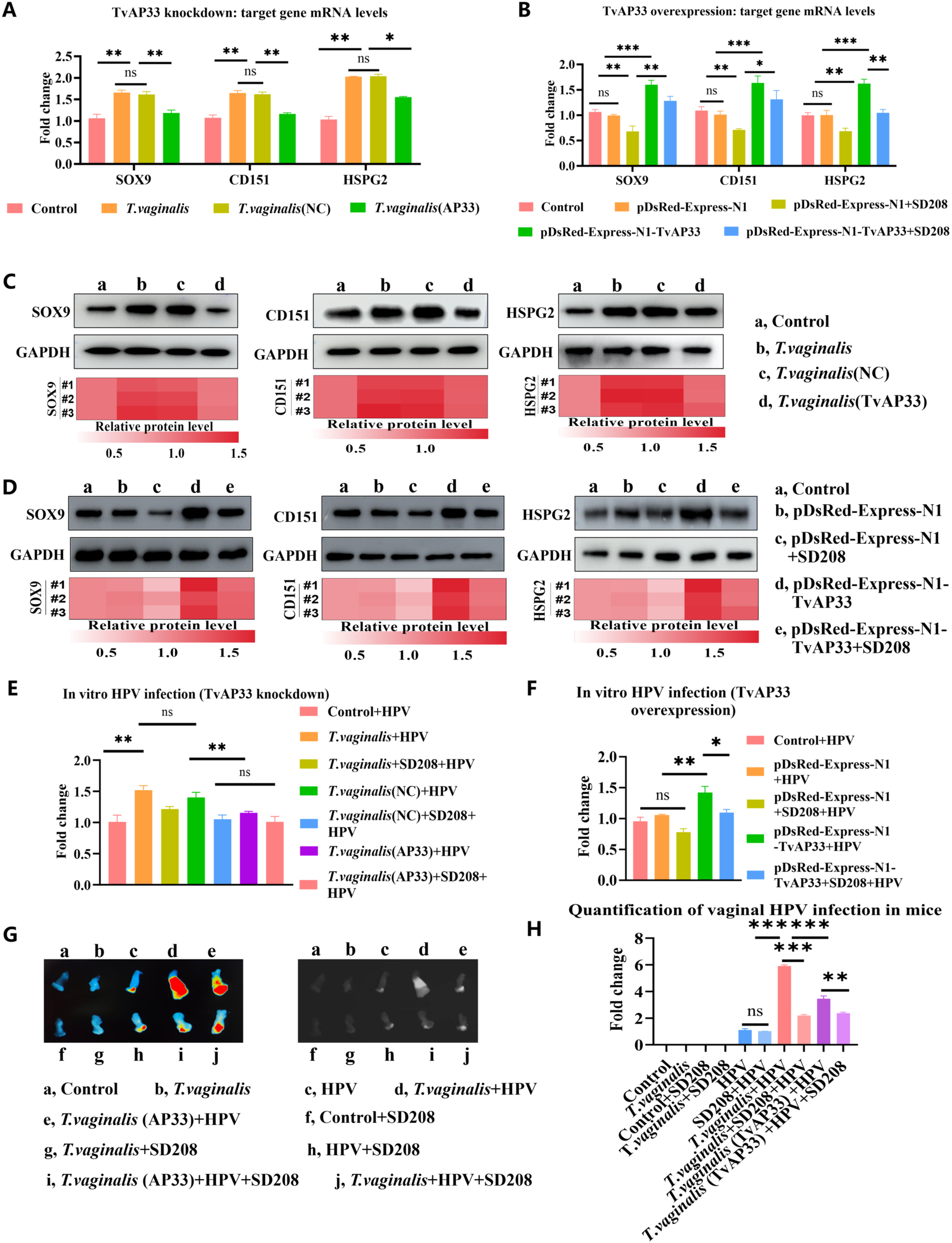
TvAP33-mediated regulation of SOX9, CD151, and HSPG2 expression and HPV pseudovirus entry: effects of TGF-β receptor inhibition. (A) qPCR analysis of SOX9, CD151, and HSPG2 mRNA levels in HaCaT cells infected with *T. vaginalis* or *T. vaginalis* with TvAP33 knockdown. (B) qPCR analysis of SOX9, CD151, and HSPG2 mRNA expression in HaCaT cells transfected with the TvAP33 expression plasmid or the corresponding empty vector, with or without SD208 treatment. (C) Western blot analysis and heatmap quantification of SOX9, CD151, and HSPG2 protein levels in HaCaT cells following *T. vaginalis* infection with or without TvAP33 knockdown. (D) Western blot analysis and heatmap quantification of SOX9, CD151, and HSPG2 protein expression in HaCaT cells transfected with the TvAP33 expression plasmid or the corresponding empty vector, with or without SD208 treatment. (E) Relative HPV18 pseudovirus entry in HaCaT cells exposed to wild-type, NC-treated, or TvAP33-knockdown *T. vaginalis*, with or without SD208 treatment. Luciferase activity was normalized to that of the HPV18 pseudovirus-only group. (F) Relative HPV18 pseudovirus entry in HaCaT cells following TvAP33 overexpression, with or without SD208 treatment. Data are presented as relative fold changes compared with the HPV18 pseudovirus-only group. (G) Representative fluorescence images of mouse vaginal tissues following exposure to RFP-tagged HPV18 pseudovirus across all groups. (H) Quantification of RFP fluorescence signals in vaginal tissues. Values are normalized to those in the HPV18 pseudovirus-only group. ns, not significant; \**P* < 0.05, \*\**P* < 0.01, \*\*\**P* < 0.001.

We next examined whether this difference affected HPV pseudovirus entry. In HaCaT cells, knockdown of TvAP33 reduced the ability of *T. vaginalis* to enhance HPV pseudovirus entry (**Fig. 8E**), whereas TvAP33 overexpression increased HPV pseudovirus entry in HaCaT cells, and this effect was reduced by co-treatment with SD208 (**Fig. 8F**). In the mouse model, TvAP33 knockdown also reduced the RFP-positive signal in vaginal tissues following RFP-tagged HPV18 pseudovirus exposure, and SD208 treatment further decreased this signal (**Fig. 8G-H**). These results are consistent with a role for TvAP33 in the *T. vaginalis*-induced increase in HPV pseudovirus entry through TGF-β/SOX9 signaling.

## Discussion

Epidemiological studies have found an association between *T. vaginalis* infection and HPV infection, but the molecular mechanisms underlying their interaction remain not fully understood. In addition to altering the local vaginal microenvironment, *T. vaginalis* may also affect susceptibility to HPV by modulating host cell factors involved in viral entry. In this study, we found that *T. vaginalis* infection increased SOX9 expression in HaCaT cells and mouse vaginal tissues. SOX9 bound to the promoter regions of HSPG2 and CD151 and promoted their transcription. We also found that TGF-β receptor signaling and p38 MAPK activity contributed to SOX9 accumulation through different regulatory processes. Further research revealed that TvAP33 derived from *T. vaginalis* is related to the above host cell responses. These results suggest that changes in host cell transcriptional regulation may be involved in the process of HPV18 pseudovirus entering following *T. vaginalis* exposure.

SOX9 is best known for its roles in embryonic development, cell differentiation, and maintenance of tissue homeostasis (Foster et al., 1994; Jo et al., 2014; Lefebvre, Dumitriu, Penzo-Méndez, Han, & Pallavi, 2007). In various disease states, especially during tumor development, the expression of SOX9 also changes and participates in regulating cell proliferation and cell characteristics (Matheu et al., 2012; Panda, Tripathi, & Biswal, 2021). This study further revealed that in epithelial cells infected by *T. vaginalis*, the expression of SOX9 also changed. The promoter-binding and reporter gene assays, together with SOX9 knockdown and overexpression assay, support a direct transcriptional regulatory role of SOX9 on HSPG2 and CD151 expression. This finding is related to the HPV entry process, as previous studies have shown that HSPG2 and CD151 are involved in the interaction between HPV particles and epithelial cells. The increase in their expression may therefore affect different stages of the interactions between HPV particles and host cells. Therefore, SOX9 may be a transcriptional regulatory factor connecting the host cell changes induced by *T. vaginalis* and the increased expression of related molecular molecules during HPV entry.

The upregulation of SOX9 induced by *T. vaginalis* was accompanied by changes in TGF-β signaling. TGF-β is involved in various cellular biological processes, including immune responses, tissue repair, and cell differentiation (Lodyga & Hinz, 2020; Travis & Sheppard, 2014). During pathogen infection, the activity of TGF-β may also change, thereby affecting the host response and the local tissue microenvironment (Fitzpatrick & Bielefeldt-Ohmann, 1999; Sanjabi, Oh, & Li, 2017). In the cell and animal models of this study, *T. vaginalis* infection all increased TGF-β production, accompanied by an increase in the phosphorylation level of SMAD2/3. After inhibiting the TGF-β receptor signal, the protein level of SOX9 and its nuclear accumulation both decreased. These results support that the TGF-β receptor signal is involved in the regulation of SOX9. However, which downstream components are involved in this process, and what roles SMAD2 and SMAD3 play respectively, still need further research.

This study also found that p38 MAPK is involved in the regulation of SOX9 protein levels. *T. vaginalis* infection increased p38 MAPK phosphorylation, and this response was reduced by SD208 treatment. After inhibiting p38 MAPK with Adezmapimod, the protein level of SOX9 decreases. The CHX assay further showed that compared with control cells, the SOX9 protein in the infected cells retains its level for a longer time, while inhibiting p38 MAPK accelerates the decrease in the protein level of SOX9. These results suggest that p38 MAPK activity contributes to the maintenance of SOX9 protein during the infection process. Thus, the increase in SOX9 protein llevel after *T. vaginalis* infection may involve more than one regulatory process: the TGF-β receptor signaling is associated with the increase in SOX9 expression and nuclear accumulation, while p38 MAPK activity contributes to its protein stability. Further clarification of the relationship between these two processes and whether p38 MAPK directly affects the degradation-related mechanism of SOX9 protein is still needed.

We also conducted a further investigation into the *T. vaginalis*-derived proteins that might be involved in the above-mentioned host cell response. Our previous research revealed that both TvAP33 and TvAP65 could promote the expression of HSPG2 and CD151, and enhance the entry of HPV pseudoviruses (Mei et al., 2025; Sheng et al., 2025). The present study further found a difference between these two proteins in their relationship with SOX9. Knockdown of TvAP33 could reduce the expression of SOX9, HSPG2, and CD151 induced by *T. vaginalis* infection, while overexpression of TvAP33 increased the expression of these proteins; SD208 treatment could weaken the above effects produced by overexpression of TvAP33. In contrast, neither knockdown nor overexpression of TvAP65 resulted in significant changes in SOX9 expression. These results suggest that TvAP33 may participate in the regulation of HSPG2 and CD151 expression through the TGF-β-related SOX9 regulatory process, while the previously observed effects of TvAP65 on these two molecules may involve other regulatory mechanisms. Currently, the specific molecular connection between TvAP33 and TGF-β production or receptor activation is not clear. Further identification of host molecules that respond to TvAP33 will help understand how this parasite protein triggers the above signal changes.

This study still has some issues that require further investigation. Firstly, the HPV18 pseudovirus system used in this study is mainly for evaluating the virus entry-related processes and cannot simulate the complete infection cycle of HPV. The luciferase signal in HaCaT cells and the RFP positive signal in mouse vaginal tissues can be used to reflect the situation of pseudovirus entry or the pseudovirus-related signals in the tissues, but they cannot prove that HPV has established a complete productive infection or undergone viral replication. Secondly, although the pharmacological inhibition experiments provide evidence for the involvement of TGF-β receptor signaling and p38 MAPK, further clarification of the specific roles of each signaling component is still necessary. In particular, the specific roles of SMAD2/3 in SOX9 regulation, as well as the p38 MAPK-dependent stability regulation mechanism of SOX9, still require in-depth research. Finally, the upstream host target of TvAP33 has not been identified, and the relationship between TvAP33 and TGF-β production also needs to be further clarified.

In conclusion, our findings indicate that *T. vaginalis* can alter the expression of HPV entry-associated molecules by influencing the signal transduction and transcriptional regulation of host cells. SOX9 contributes to the increased expression of HSPG2 and CD151, while TGF-β receptor signaling and p38 MAPK activity are involved in the regulation of SOX9 expression and protein stability. TvAP33, but not TvAP65, was associated with this SOX9-related response. This study provides further mechanistic evidence for understanding how *T. vaginalis* affects HPV18 pseudovirus entry through changes in host epithelial cells.

## Materials and methods

### Ethical approval

All animal experiments were reviewed and approved by the Animal Ethics Committee of Henan Medical University (approval no. XYLL-20250159). Female BALB/c-nu mice aged 6-8 weeks were housed under specific pathogen-free (SPF) conditions with sterile food and water. All animal manipulations strictly followed institutional animal welfare guidelines to minimize suffering.

### Cell culture and *T. vaginalis* strain maintenance

Human keratinocyte HaCaT and HEK293T cell lines were purchased from Procell Life Science & Technology (Wuhan, China). Both cell lines were cultured in high-glucose Dulbecco’s modified Eagle’s medium (DMEM) supplemented with 10% fetal bovine serum (FBS) and 1% penicillin-streptomycin, maintained at 37 °C in a humidified incubator with 5% CO₂.

The *T. vaginalis* isolate used in this study was maintained in our laboratory and had previously been identified as actin genotype E by PCR-based restriction fragment length polymorphism (PCR-RFLP) analysis, as described by Zhang et al.(Zhang et al., 2018). The isolate has been maintained in the laboratory and used in subsequent research. *T. vaginalis* trophozoites were cultured in TYM medium supplemented with 20% FBS and antibiotics at 37 °C, and trophozoites in logarithmic growth phase were used for all experiments.

### *In vitro* and *in vivo* infection models

All infection protocols were modified from a previously published method (Mei et al., 2025).

*In vitro T. vaginalis* infection: HaCaT cells were seeded into 6-well plates at 1 × 10⁶ cells per well. After cell attachment, the monolayers were washed twice with pre-warmed PBS, followed by co-culture with 1 × 10⁶ *T. vaginalis* trophozoites in 2 mL complete DMEM for 24 h at 37 °C with 5% CO₂.

*In vivo T. vaginalis* infection: Female BALB/c-nu mice (6 weeks old) received subcutaneous injections of estradiol valerate (500 μg in 100 μL sesame oil) on days 1 and 8. From day 6 to day 9, dexamethasone (10 mg/kg in 100 μL PBS) was intraperitoneally administered daily for immunosuppression. On day 10, 1 × 10⁶ *T. vaginalis* trophozoites suspended in 10 μL TYM medium were delivered intravaginally.

*In vitro* HPV infection: Luciferase-tagged HPV18 pseudoviruses (Genemax Biotech, Shanghai, China) were added to HaCaT cells at a final concentration of 5 × 10⁵ TU/mL. After 48 h incubation, luciferase activity was quantified using a Luciferase Reporter Assay Kit on a Multiskan SkyHigh microplate reader (Thermo Fisher Scientific, Waltham, MA, US).

*In vivo* HPV infection: Mice were pre-treated with subcutaneous medroxyprogesterone acetate (3 mg per mouse) on day 1. On day 5, the vaginal epithelium was gently abraded using sterile cell brushes. Each mouse was then inoculated intravaginally with a mixture of 9 μL RFP-tagged HPV18 pseudovirus (5 × 10⁵ TU/mL) and 3 μL of 4% carboxymethylcellulose. Twenty-four hours post-HPV administration, mice were euthanized by CO₂ inhalation, and vaginal tissues were collected. RFP fluorescence signals were detected using an IVIS Spectrum 2 imaging system (PerkinElmer, Waltham, MA, US).

### Transcriptome sequencing and transcription factor screening

HaCaT cells were infected with *T. vaginalis* for 24 h, after which trophozoites were removed by extensive washing with PBS. Total RNA was extracted and subjected to transcriptome sequencing by Pasonano Biotechnology (Shanghai, China). Three independent biological replicates were analyzed per group. Differentially expressed genes (DEGs) were identified using DESeq2 with an adjusted *P* value < 0.05 and |log_2_ fold change| > 1.

To identify transcription regulators potential associated with the regulation of HSPG2 and CD151, candidate transcription factors were predicted using the JASPAR and KnockTF databases and intersected with the DEGs identified by RNA-seq. Selected candidates were further validated by qPCR, followed by protein-level confirmation of selected candidates in infected HaCaT cells and mouse vaginal tissues, together with immunohistochemical staining *in vivo*. Primer sequences are listed in **Table 1**.

**Table 1.**
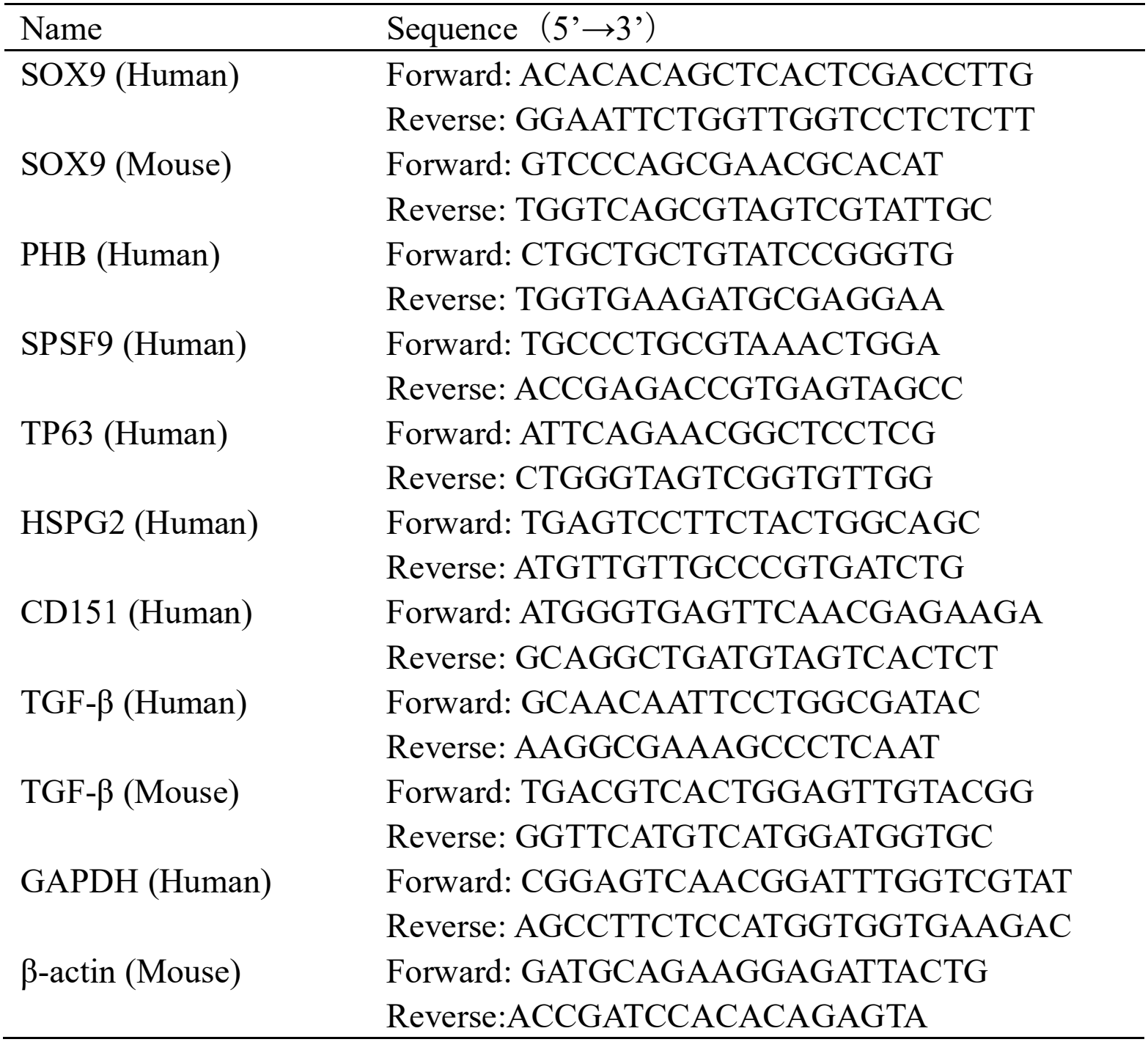
Primer sequences used for qPCR.

### siRNA knockdown and overexpression plasmid transfection

siRNAs targeting TvAP33 and TvAP65 were adopted from our previously study (Mei et al., 2025). Three independent siRNAs targeting SOX9 and a scrambled negative-control siRNA were synthesized by GentleGen Biotechnology Co., Ltd. (Suzhou, China). Lipofectamine 2000 was used totransfect siRNAs into *T. vaginalis* trophozoites and HaCaT cells as described previously (Mei et al., 2025). Knockdown efficiency was assessed via qPCR and western blot, and the siRNA with the strongest SOX9 silencing efficiency was selected for subsequent functional assays (**Supplementary file 3: Figure S3**). The siRNA sequences are listed in **Table 2**.

**Table 2.**
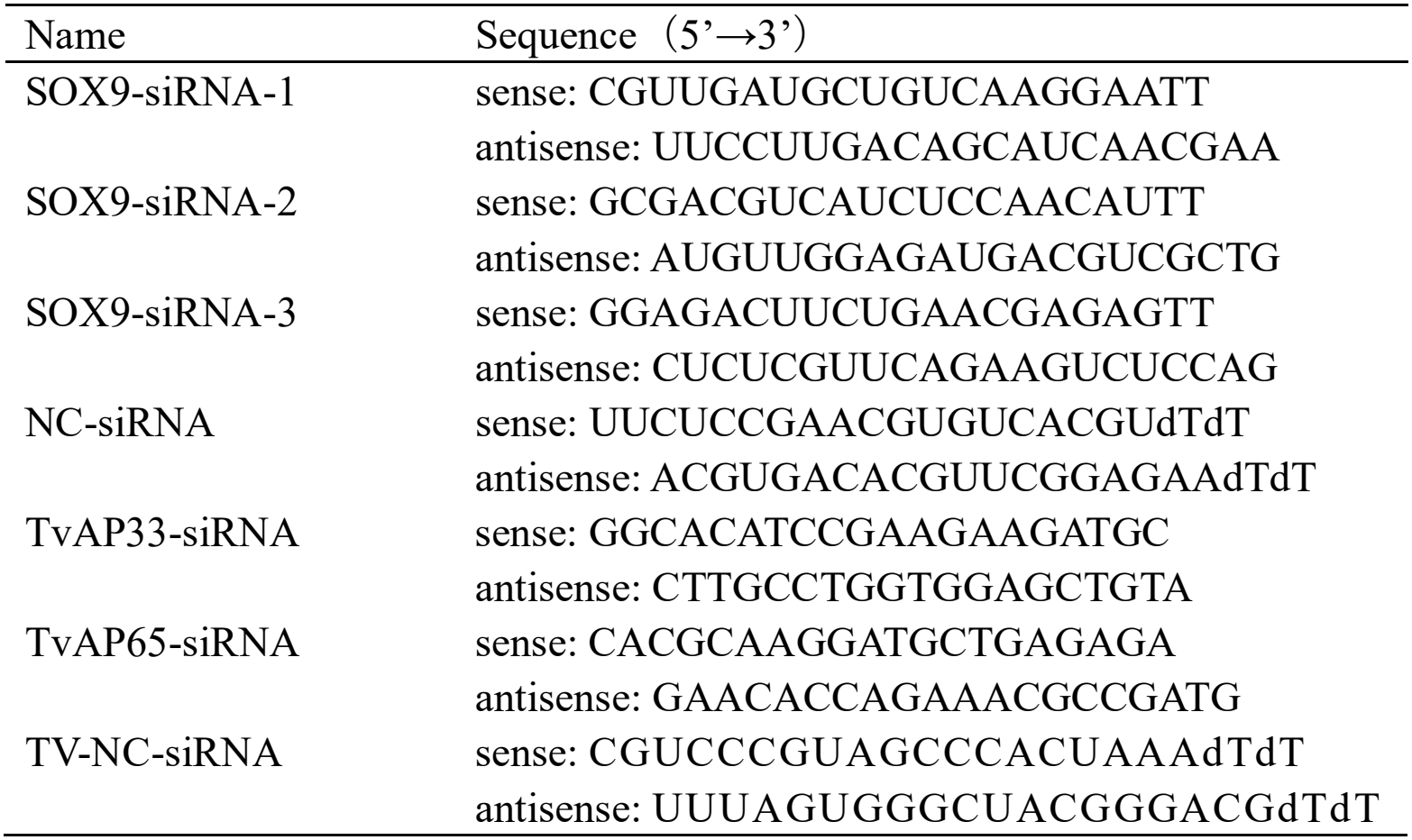
Sequences of siRNAs used for gene knockdown.

For overexpression assays, the expression plasmids pDsRed-N1-TvAP33, pCMV-3HA-TvAP65, and pCAGGS-HA-SOX9 were used. HaCaT cells (1 × 10⁶ cells) were transfected with 2,500 ng of plasmid DNA using 10 μL of Lipofectamine 2000, as described previously (Mei et al., 2025). The corresponding empty vectors were used as negative controls.

### Chromatin immunoprecipitation followed by qPCR (ChIP-qPCR)

Potential SOX9-binding motifs in the promoter regions of HSPG2 and CD151 were predicted using the JASPAR database. HaCaT cells were cross-linked with formaldehyde, lysed, and chromatin was fragmented by sonication. ChIP was performed using an anti-SOX9 antibody (Thermo Fisher Scientific, Waltham, MA, USA; Cat. No. 14-9765-82). Normal IgG was included as a negative control. Immunoprecipitation was carried out using the manufacturer’s protocol (Absin Bioscience, Shanghai, China). Purified immunoprecipitated DNA was analyzed by qPCR with primers targeting the predicted SOX9-binding regions. Primer sequences are listed in **Table 3**.

**Table 3.**
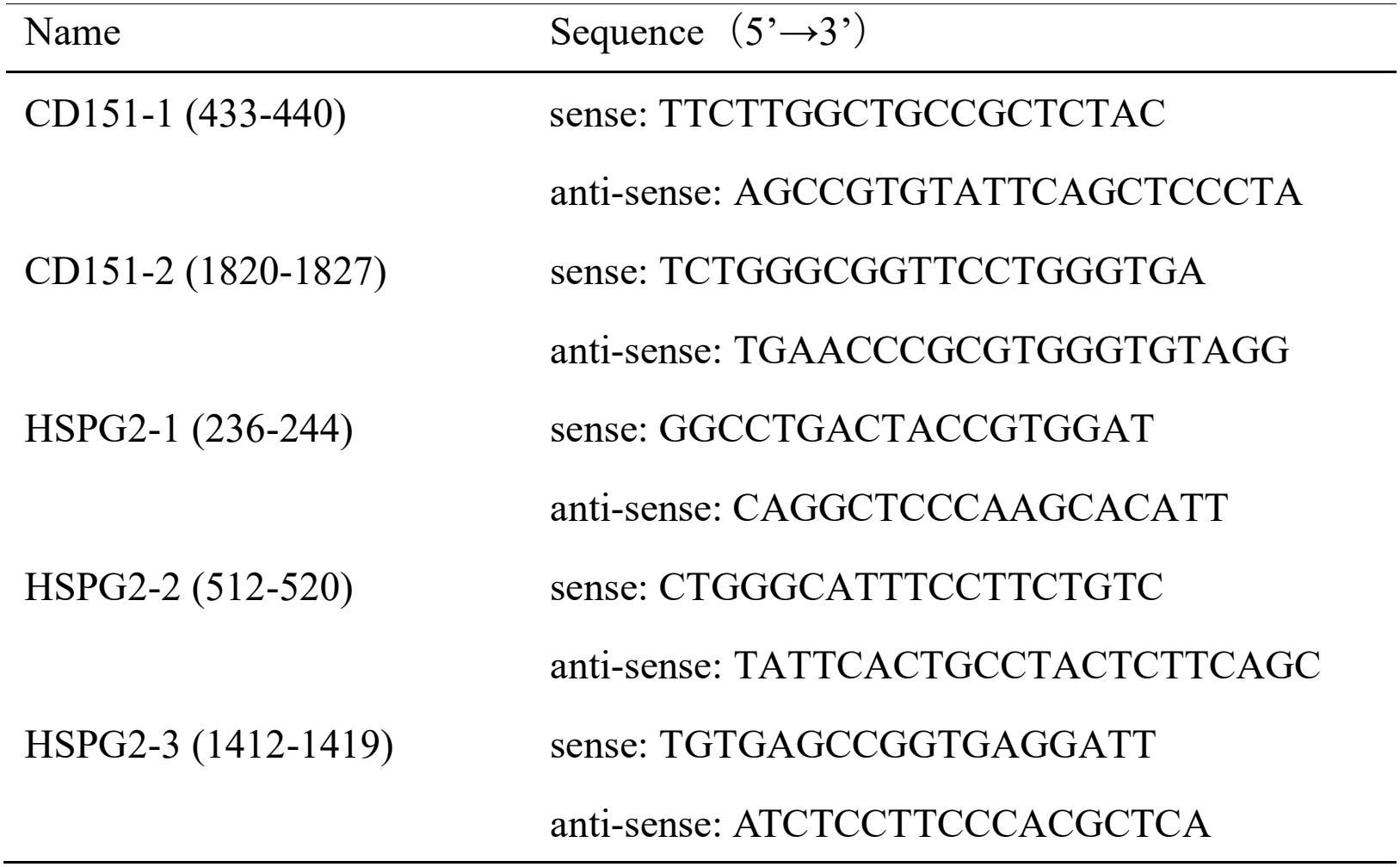
Primer sequences used for ChIP-qPCR analysis of SOX9 binding.

### Dual-luciferase reporter assay

Wild-type promoter sequences of HSPG2 and CD151 were cloned into the pGL3-Basic vector at XhoI and HindIII restriction sites by Youkang Biotechnology (Hangzhou, China). Mutant reporter plasmids containing mutated SOX9 binding motifs were generated using the Mut Express II Fast Mutagenesis Kit V2 (Vazyme Biotech, Nanjing, China). Mutagenesis primers are listed in **Table 4**.

**Table 4.**
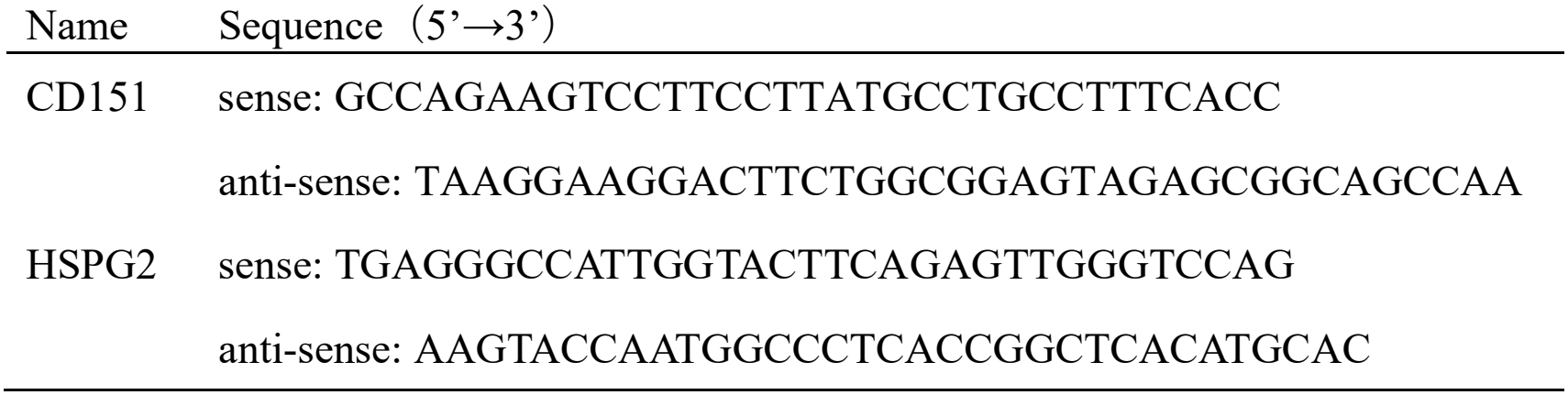
Primer sequences used for dual-luciferase reporter assay.

HEK293T cells received co-transfection of pRL-TK (internal control) plus combinations of empty pCAGGS-HA / pCAGGS-HA-SOX9 and empty pGL3-Basic / wild-type HSPG2/CD151 reporter / mutant HSPG2/CD151 reporter to generate six distinct transfection groups. Luciferase signals were detected with the Double-Luciferase Reporter Assay Kit (Genecreate Biotech, Wuhan, China). Firefly luciferase activity was normalized to Renilla signals to calculate relative promoter activity.

### Measurement of TGF-β expression and secretion

*In vitro*: HaCaT cells were divided into control and *T. vaginalis*-infected groups. After 24 h, cellular TGF-β mRNA and protein levels were measured via qPCR and western blot, secreted TGF-β in culture supernatants was quantified using human TGF-β ELISA kits (Yifeixue Biotechnology Co., Ltd., Nanjing, China).

*In vivo*: Mice were assigned to three groups: untreated control, estradiol valerate-only (EV) control, and *T. vaginalis*-infected group. The EV group received estradiol valerate injections without parasite exposure to account for the potential effect of estrogen treatment on TGF-β secretion. Twenty-four hours after *T. vaginalis* infection, vaginal tissues were harvested for qPCR, western blot and immunohistochemical analysis of TGF-β. Vaginal lavage fluid was also collected, and TGF-β concentrations were measured using the same ELISA kit.

### Pharmacological inhibition assays

Inhibition of TGF-β receptor signaling: HaCaT cells were treated with different concentrations of SD208 for indicated durations to determine suitable conditions. Based on SOX9 suppression efficiency and cell viability assessment, 3 μM SD208 treatment for 6 h was selected as the suitable condition for subsequent TGF-β signaling inhibition experiments (**Supplementary file 4: Figure S4**). SOX9 expression was evaluated via qPCR and western blot, and trypan blue staining was performed to exclude compound cytotoxicity. For *in vivo* inhibition, mice received 100 μL SD208 (10 mg/mL) by daily intragastric administration on days 3, 4 and 5 post-*T. vaginalis* infection.

Inhibition of p38 MAPK: HaCaT cells were seeded in 6-well plates at 2-3 × 10⁵ cells per well and cultured to ∼70% confluence before treatment. Five experimental groups were set, including untreated control, DMSO control, Adezmapimod, *T. vaginalis* alone, and *T. vaginalis* + Adezmapimod co-treatment. Adezmapimod was dissolved in DMSO and diluted to a working concentration of 20 μM in DMEM. HaCaT cells were pretreated with Adezmapimod for 24 h and subsequently infected with *T. vaginalis* in the presence of Adezmapimod for another 24 h. Total protein was extracted for western blot analysis of SOX9.

Cycloheximide (CHX) chase assay: The experimental groups included Control+ CHX, *T. vaginalis* + CHX, and *T. vaginalis* + Adezmapimod + CHX. Cells were pre-incubated with 20 μM Adezmapimod for 24 h and washed thoroughly. The cells were subsequently incubated in complete medium containing 50 μg/mL CHX, with *T. vaginalis* added to the relevant groups. The time of CHX addition was defined as 0 h. Cell lysates were collected at 0, 2, 4, 6 and 8 h post-CHX exposure, and SOX9 protein levels were assessed by western blot.

### Molecular and histological analyses

Quantitative real-time PCR (qPCR): Total RNA was isolated using TRIzol reagent (Thermo Fisher Scientific). Complementary DNA was reverse-transcribed with a Takara reverse transcription kit. qPCR amplification was performed using SYBR Green Master Mix (Takara Bio, Beijing, China) on a CFX96 Touch Real-Time PCR System (Bio-Rad). Relative gene expression levels were normalized to GAPDH for human HaCaT cell samples and β-actin for mouse vaginal tissue samples, and calculated using the 2^-ΔΔCt^ method.

Western blot: Cell or tissue protein lysates were separated by SDS-PAGE, and transferred onto PVDF membranes. After blocking with 5% non-fat milk, the membranes were incubated with primary antibodies overnight at 4 °C, then incubated with HRP-conjugated secondary antibodies. Protein bands were visualized using enhanced chemiluminescence substrates (Thermo Fisher Scientific), and band intensities were quantified using ImageJ software.

ELISA, Immunofluorescence and Immunohistochemistry: TGF-β concentrations in cell culture supernatants and mouse vaginal lavage fluid were measured using commercial ELISA kits according to the manufacturers’ instructions. Immunofluorescence staining was performed to examine SOX9 localization in HaCaT cells. Immunohistochemistry was used to assess protein expression in paraffin-embedded mouse vaginal tissue sections.

### Statistics

Statistical analyses were performed using GraphPad Prism and SPSS. Data are presented as mean ± SD from at least three independent biological replicates. Comparisons between two groups were performed using an unpaired Student’s t-test. For comparisons involving more than two groups, one-way analysis of variance (ANOVA) followed by Tukey’s multiple comparison test was used. A *P* value < 0.05 was considered statistically significant.

### Use of AI-assisted tools

OpenAI’s ChatGPT was used during the preparation of this manuscript to assist with language editing, translation, and sentence restructuring. This assistance was applied throughout the manuscript. AI tools were not used to generate experimental data, perform data or statistical analyses, or interpret experimental results, or produce any experimental results. All AI-assisted text was carefully reviewed, verified, and revised by the authors. The authors take full responsibility for the accuracy, integrity, and content of the manuscript.

## Acknowledgements

We sincerely thank all laboratory members for valuable academic discussions and technical assistance throughout the whole experiment process. We are grateful to the staff of the public experimental platform for their support in instrument operation and experimental testing. This work was jointly supported by the National Natural Science Foundation of China (No. 82502746), University-Enterprise Collaborative Innovation Program of Henan Province (No. 26AXQXT057), Doctoral Scientific Research Activation Foundation of Henan Medical University (No. XYBSKYZ202140) (all awarded to Xuefang Mei); Training Plan for Young Backbone Teachers in Colleges and Universities of Henan Province (No. 2023GGJS104), Science and Technology Planning Project of Henan Province (No. 232102311113), Program for Science & Technology Innovation Talents in Higher Education of Henan Province (No. 25HASTIT051), and Opening Foundation of Shangqiu Medical College (No. KFKT23007) (all awarded to Zhenchao Zhang).

## Additional information

| **Funder** | **Grant reference number** | **Author** |
|---|---|---|
| National Natural Science Foundation of China | 82502746 | Xuefang Mei |
| University-Enterprise Collaborative Innovation Program of Henan Province | 26AXQXT057 | Xuefang Mei |
| Doctoral Scientific Research Activation Foundation of Henan Medical University | XYBSKYZZ202140 | Xuefang Mei |
| Young Backbone Teachers in Colleges and Universities of Henan Province | 2023GGJS104 | Zhenchao Zhang |
| Natural Science Foundation of Henan Province | 252300423183 | Zhenchao Zhang |
| Program for Science & Technology Innovation Talents in Higher Education of Henan Province | 25HASTIT051 | Zhenchao Zhang |
| Opening Foundation of Shangqiu Medical College | KFKT23007 | Zhenchao Zhang |
| The funders had no role in the study design, data collection and analysis, decision to publish or preparation of the manuscript. |  |  |

### Author contributions

Yani Zhang: Investigation, Data curation, Formal analysis, Visualization; Tianmeng Song: Investigation, Formal analysis; Yichen Zhao: Investigation, Formal analysis; Fanqiang Wu: Investigation; Jiahao Wang: Investigation; Xiaowei Tian: Resources; Zhenke Yang: Supervision, Validation; Shuai Wang: Supervision, Validation; Zhenchao Zhang: Supervision, Funding acquisition, Writing-review and editing; Xuefang Mei: Conceptualization, Supervision, Writing-original draft, Writing-review and editing, Funding acquisition

### Ethics

All animal experiments were reviewed and approved by the Ethics Review Committee of Henan Medical University (approval no. XYLL-20250159).

## Additional files

### Supplementary files

**Supplementary file 1: Figure S1.** Total SMAD2, SMAD3, and p38 MAPK protein levels in HaCaT cells following *T*. vaginalis infection and SD208 treatment. (A-C) Quantification of total SMAD2 (A), total SMAD3 (B), and total p38 MAPK (C) protein levels at the indicated time points (0, 0.5, 1, 2, and 4 h). HaCaT cells were subjected to the indicated treatments: control, DMSO vehicle control, SD208 alone, *T. vaginalis* infection, or *T. vaginalis* infection combined with SD208 treatment. The corresponding western blot results are presented in Figures 4 and 6. No significant changes in the total protein levels of SMAD2, SMAD3, or p38 MAPK were detected across the treatment groups or time points. ns, not significant.

**Supplementary file 2: Figure S2.** Effects of TvAP65 knockdown and overexpression on SOX9 expression. (A) qPCR analysis of SOX9 mRNA expression in HaCaT cells following infection with wild-type *T. vaginalis*, negative control siRNA-transfected *T. vaginalis* (*T. vaginalis* NC), or TvAP65-knockdown *T. vaginalis* (*T. vaginalis* TvAP65). (B) qPCR analysis of SOX9 mRNA expression in HaCaT cells transfected with the empty pCMV-3HA vector or the TvAP65-overexpression plasmid (pCMV-3HA-TvAP65), with or without SD208 treatment. (C) Western blot analysis and heatmap quantification of SOX9 protein expression in HaCaT cells infected with TvAP65-knockdown *T. vaginalis*. (D) Western blot analysis and heatmap quantification of SOX9 protein levels in HaCaT cells overexpressing TvAP65, with or without SD208 treatment. These results demonstrate that neither knockdown nor overexpression of TvAP65 altered SOX9 mRNA or protein levels. ns, not significant; \*\**P* < 0.01, \*\*\**P* < 0.001.

**Supplementary file 3: Figure S3.** Evaluation of SOX9 knockdown efficiency using three independent siRNAs in HaCaT cells. (A-B) qPCR and western blot analyses of SOX9 mRNA and protein expression, respectively, in HaCaT cells under different transfection conditions: untreated control, Lipofectamine 2000 alone, negative control siRNA (NC-siRNA), and three independent SOX9-targeting siRNAs (SOX9-siRNA-1, SOX9-siRNA-2, and SOX9-siRNA-3). SOX9-siRNA-2 showed the greatest reduction in SOX9 expression and was selected for subsequent experiments. ns, not significant; \*\*\**P* < 0.001.

**Supplementary file 4: Figure S4.** Assessment of SD208 treatment conditions and cell viability in HaCaT cells. (A) qPCR analysis of SOX9 mRNA expression in HaCaT cells treated with SD208 at 1, 3, and 5 μM for the indicated time points (0, 2, 4, 6, 12, 24, 48, and 72 h). (B) Western blot analysis of SOX9 protein expression in HaCaT cells treated with different concentrations of SD208 at the indicated time points. (C) Representative images of Trypan blue exclusion assay showing HaCaT cell viability following SD208 treatment at different concentrations (1, 3, and 5 μM) and incubation durations (0, 6, 12, 24, and 48 h). (D) Quantification of cell viability under the indicated treatment conditions. No significant cytotoxic effects were observed under the selected experimental condition. Treatment with 3 μM SD208 for 6 h was selected for subsequent experiments based on SOX9 suppression and cell viability. ns, not significant; \*\**P* < 0.01, \*\*\**P* < 0.001.

## Data availability

The original contributions presented in the study are included in the article. Further inquiries can be directed to the corresponding author.

---

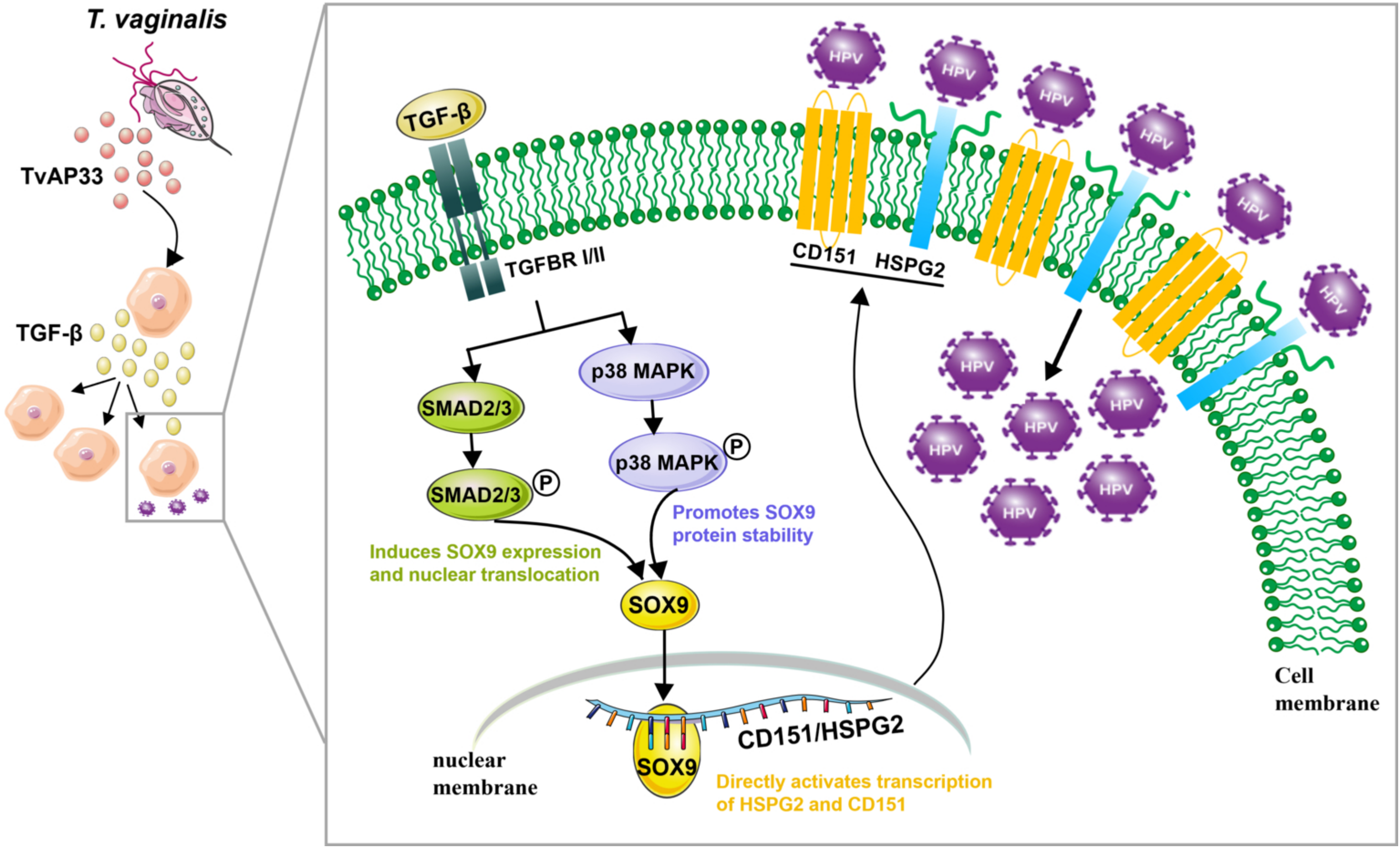

